# BiocontrolBase integrates literature, ecological relationships and experimental records for biological control research

**DOI:** 10.64898/2026.12.19.775422

**Authors:** Yi-Fei Sun, Ying Li, Shiyun Liu, Hafiza Javaria Ashraf, Hao-Sen Li, Hong Pang

## Abstract

Evidence on the diet, distribution and efficacy of natural enemies is scattered across publications and databases. We developed BiocontrolBase to search these sources together and link answers to the underlying records. It combines literature searches with graph queries and retrieval of experimental data. The platform covers approximately 13,800 natural enemy species, 2,800 pest species and 8,500 host plant species. It contains approximately 52,000 pest–host associations, 16,000 associations between natural enemies and pests, and 46,000 literature records. Experimental and omics data currently cover ladybird beetles.

A dictionary lookup followed by a language model for unmatched terms correctly normalized 374 of 378 names (98.94%). Hybrid literature retrieval achieved a mean normalized discounted cumulative gain at rank 50 of 0.4069 across 36 questions with confirmed relevant documents. Of 208 questions requiring a graph query, 199 (95.67%) yielded queries that ran successfully and met the specified constraints. One evaluator scored answers to 246 questions across five categories. The full system scored significantly higher in 38 of 55 comparisons with 11 other configurations after Holm correction within each category. For experimental questions, it outscored all three configurations with fewer databases and seven of eight public model configurations. These results support using BiocontrolBase to locate and review evidence within the taxa and questions studied.

## 1. Introduction

Predators, parasitoids and pathogens help suppress pest populations and reduce reliance on synthetic pesticides in integrated pest management (Barzman et al., 2015; Baker et al., 2020). Selecting a natural enemy for a particular crop requires more than identifying the pest. Researchers need to know which species attack that pest, where they occur and how well they control it under relevant conditions. Finding this evidence can be laborious because it is scattered across publications, taxonomic resources, ecological records and experimental datasets (Heimpel and Mills, 2017).

Research on artificial intelligence in biological control has explored how to monitor and manage the mass production of natural enemies. Javed et al. (2025) reviewed applications of machine learning and computer vision in environmental control, behavioral monitoring and quality assurance. They identified limited data availability and high initial costs as barriers to adoption. Researchers face a related information problem when they need to connect observations of species interactions with evidence from experiments.

Large language models (LLMs) allow users to ask questions about scientific evidence in natural language. In specialized domains, however, they can produce unsupported statements whose sources are difficult to trace (Lewis et al., 2020; Ji et al., 2023). Retrieval-augmented generation (RAG) gives the model access to external evidence when it prepares an answer (Lewis et al., 2020).

Agricultural RAG systems draw on different sources according to the task. Chen et al. (2025) combined hybrid retrieval and reranking to provide source-linked answers about Arabica coffee cultivation in Yunnan. Liu et al. (2026) incorporated time into retrieval for crop pest and disease management, and Han et al. (2026) combined several information sources to answer goat farmers’ questions. Other systems link documents to structured data. PlantGPT combines literature with phenotype–gene relationships in *Arabidopsis thaliana* (Zhang et al., 2025), and TRDC-RAG combines dense retrieval with a knowledge graph for agricultural questions (Li et al., 2026).

In biological control, a paper may mention a crop, a pest and a natural enemy without documenting how the three interact. A knowledge graph can represent the direction of each interaction and restrict a search to particular species or locations (Peng et al., 2025; Mavromatis et al., 2025). Such searches require consistent names, links between names and biological entities, and queries that follow the graph schema (Soman et al., 2024; Feng et al., 2025; Mavromatis et al., 2025). Publications and experimental records supply the context needed to interpret those links. A key question is when access to all three sources improves the answers researchers receive.

We developed BiocontrolBase, a web platform for browsing biological control records and querying them through a natural language interface, BiocontrolRAG. BiocontrolRAG retrieves evidence from LiteratureDB, BiocontrolDB and ExperienceDB. Users can browse crop, pest and natural enemy catalogs and inspect species pages for taxonomy, geographic distribution and ecological interactions. Separate pages provide current information on biological control products.

LiteratureDB ranks publications, BiocontrolDB represents ecological relationships in a knowledge graph, and ExperienceDB links descriptions of experiments and omics datasets to structured records. We evaluated the normalization of scientific names, literature retrieval and the generation of graph queries from natural language. We then compared answer quality across five question categories to assess when combining the three databases improved performance.

## 2. Materials and methods

### 2.1. Data sources and database construction

#### LiteratureDB

We collected bibliographic records on biological control and pest management for publications dating from 1950 to 2026. Sources included *BioControl, Biological Control, Biocontrol Science and Technology, Crop Protection, Journal of Pest Science* and *Pest Management Science*. We also included the *Chinese Journal of Biological Control, Acta Phytophylacica Sinica, Acta Entomologica Sinica* and *Journal of Environmental Entomology*. Where available, we retained the title, authors, year, journal, volume, pages, keywords, abstract and digital object identifier (DOI). We assigned each publication a unique identifier (paper_id) and represented its bibliographic record as a LlamaIndex text node. We generated embeddings with DashScope’s text-embedding-v3 and stored them in ChromaDB 1.5.5. We used a hierarchical navigable small-world index (Malkov and Yashunin, 2020) with cosine similarity. New records can be added incrementally.

#### BiocontrolDB

We manually extracted pest–host and natural enemy–pest associations from the literature and combined them with distribution records, predation observations, taxonomic information and biological traits. For ladybird beetles (Coccinellidae), the specialist database LadybirdBase provided taxonomic names, feeding relationships and distribution records (Sun et al., 2026). For other natural enemies, pests and host plants, we used broader taxonomic resources, including the EPPO Global Database, Wikispecies and iNaturalist (EPPO, 2026; Wikispecies, n.d.; iNaturalist, n.d.). We stored the standardized records in a Neo4j property graph with five node labels (Host, Pest, NaturalEnemy, Distribution and PredationObservation). Relationships included FEEDS_ON, DISTRIBUTED_IN, PREDATOR, PREY and OBSERVED_AT. We used deterministic identifiers and the MERGE clause in Cypher, Neo4j’s query language, to consolidate duplicate entities and relationships. We then added or updated taxonomic and biological attributes on existing nodes.

#### ExperienceDB

We obtained experimental, genomic, transcriptomic and microbiome records for ladybirds from LadybirdBase (Sun et al., 2026). Each record retained a unique identifier and a detailed description. We embedded and indexed the descriptions in ChromaDB using the same procedure as for LiteratureDB. The identifiers link retrieved descriptions to the corresponding structured records in Neo4j.

### 2.2. Retrieval and answer generation

BiocontrolRAG searches all three databases concurrently for each question (Fig. 1). LiteratureDB returns ranked publications, BiocontrolDB supplies ecological relationships, and ExperienceDB retrieves structured experimental and omics records. The system retains the records from each database so that users can inspect the evidence behind an answer.

**Fig. 1.**
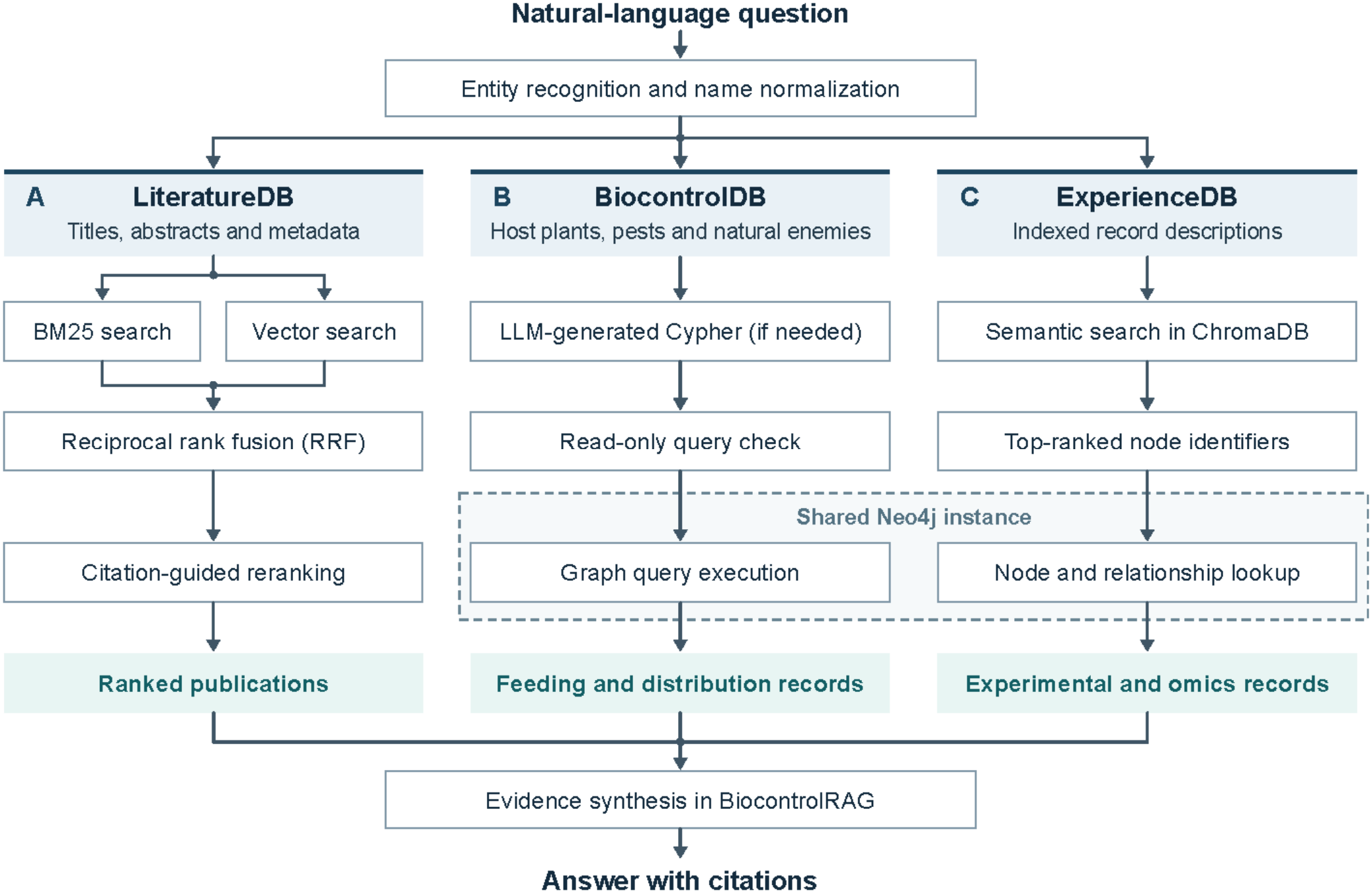
Retrieval and answer generation in BiocontrolRAG. (A) LiteratureDB combines lexical and vector searches by reciprocal rank fusion (RRF). (B) BiocontrolDB uses read-only Cypher queries when a question requires traversal, filtering or aggregation. (C) ExperienceDB retrieves candidate identifiers from ChromaDB and uses them to locate records and relationships in Neo4j. BiocontrolDB and ExperienceDB share a Neo4j instance.

#### 2.2.1. Scientific name normalization

We compared seven methods for mapping names and spelling variants to standardized scientific names.

1. **Vector search**. We embedded each term with DashScope’s text-embedding-v3 and retrieved the 10 nearest records from ChromaDB.
2. **Lexical search**. We indexed the same records with BM25Okapi and retained the 10 highest-scoring matches (Robertson and Zaragoza, 2009). We segmented Chinese text with jieba and converted English and Latin tokens to lowercase.
3. **Hybrid search**. We ran both searches in parallel and combined their top 10 lists by reciprocal rank fusion (RRF) with a constant of 60 (Cormack et al., 2009). We retained the 10 records with the highest combined scores.
4. **Dictionary lookup**. A Python dictionary returned all exact matches for a normalized input term without calling an LLM.
5. **Dictionary lookup followed by hybrid search**. We accepted exact dictionary matches and applied method 3 to unmatched terms.
6. **DeepSeek alone**. We submitted each term separately to DeepSeek V4 Pro through the Responses API and requested one scientific name or the string UNKNOWN. We set the temperature to 0.1, disabled web search and set reasoning effort to none.
7. **Dictionary lookup followed by DeepSeek**. We accepted exact dictionary matches and applied method 6 to unmatched terms.

For methods 1–3, we asked DeepSeek-v4-Pro, with thinking disabled, to select one of the 10 candidates by citing its identifier. If the model cited none, we retained the first candidate in the original ranking. We also varied the candidate pool from 1 to 10 records and compared each selection with that from the full pool.

We measured accuracy as the proportion of terms for which the predicted scientific name exactly matched the reference name. The 378 terms included 100 English and 67 Chinese common names, 80 misspelled scientific names and 31 potentially ambiguous names. The remaining 100 were abbreviated binomials, 70 with a space after the genus initial and 30 without one.

#### 2.2.2. Literature retrieval and evaluation

We evaluated BM25, vector search and hybrid retrieval at three search depths (Search K = 10, 20 or 50). For vector search, we embedded each question with text-embedding-v3 and queried ChromaDB through PersistentClient and the LlamaIndex ChromaVectorStore. The search returned the highest-ranked documents with their scores, text and bibliographic metadata.

For BM25, we concatenated each title and abstract and converted the text to lowercase. We segmented Chinese text with jieba and retained numerical expressions and English words, including those containing hyphens or apostrophes. We applied the same tokenization to each query and ranked documents with BM25Okapi.

Hybrid retrieval ran BM25 and vector search in parallel at the same search depth. We matched documents by paper_id and combined the two rankings using RRF with equal weights (Cormack et al., 2009). For document *d*, the score was

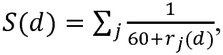

where *r*_*j*_(*d*) is the rank of the document in channel j. Ranks start at 1, and the sum includes only channels that retrieved the document. We retained the highest-scoring documents up to the search depth.

For citation-guided reranking, we passed the first 10, 20 or 50 documents (Rerank N) to an LLM, subject to the search depth. We placed cited documents first, in order of first citation in the model response. Uncited documents retained their relative order from the original or fused ranking. We then prepared the top 10, 20 or 50 documents for the final answer, up to the number reranked. Varying this last limit left the ranking unchanged. The 30 configurations therefore yielded 18 sets of rankings, six per method. We recorded retrieval and reranking times and counted input tokens for reranking and the prepared answer context. This evaluation ended before the final answer generation step.

A publicly available LLM screened candidate papers for each of the 50 development questions. We manually reviewed the shortlisted papers and labeled a question–document pair as relevant only after confirmation. This yielded 1,813 confirmed pairs, distributed across 36 questions. We matched retrieved records to these judgments by question number and paper_id. We subsequently checked whether each question number referred to the same question across runs.

For question *q*, let rel_*q*_ (*i*) equal 1 if the document at rank *i* was confirmed as relevant and 0 otherwise. Let *G*_*q*_ denote the set of confirmed relevant documents for that question. At evaluation cutoff *K*, equal here to the number of documents reranked, we calculated the following measures (Manning et al., 2008).

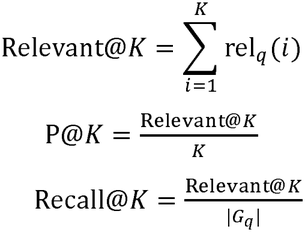

We calculated discounted cumulative gain (DCG) by assigning greater weight to relevant documents near the top of the list. We divided DCG by the ideal gain for the same question (Järvelin and Kekäläinen, 2002).

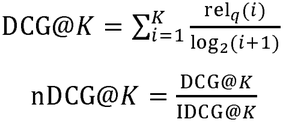

Here, IDCG@*K* is the discounted cumulative gain when all confirmed relevant documents rank first. We averaged precision over all 50 questions and recall and normalized discounted cumulative gain (nDCG) over the 36 questions with at least one confirmed relevant document. We calculated microaveraged recall by dividing the total number of retrieved relevant pairs by 1,813. Because screening could miss relevant papers, these measures describe retrieval against the confirmed set (Buckley and Voorhees, 2004).

#### 2.2.3. Ecological graph queries in BiocontrolDB

We used a prespecified criterion to identify questions requiring a graph query. A question qualified if it required traversal, filtering or aggregation over entities and relationships in BiocontrolDB. Of the 246 questions, 208 required a Cypher query. We excluded the other 38 from the query assessment but retained them in the end-to-end evaluation.

For each applicable question, we supplied DeepSeek V4 Pro with the question, permitted node labels, relationship types and property schema. We requested one Cypher statement at a temperature of 0.1 with an output limit of 8,192 tokens. The system accepted only read-only queries based on MATCH and rejected write clauses before executing the query in a Neo4j read transaction. It serialized the returned nodes, relationships and paths for use as evidence.

A query was fully compliant if it executed without error and addressed the question while satisfying all specified entity, relationship, filtering and aggregation constraints. When a query returned no records, the system reported that the current graph contained no matching record.

#### 2.2.4. Retrieval of experimental and omics records from ExperienceDB

ExperienceDB uses semantic search to match broad or incomplete descriptions to experimental, life history and omics records. With vector search enabled, it retrieves 30 candidate node identifiers from ChromaDB for the normalized question. It then retrieves the corresponding nodes and relationships from Neo4j and passes up to 80 relationship records to the answer model.

#### 2.2.5. Evidence integration and answer generation

BiocontrolRAG identifies biological entities in the question and combines the publications, ecological relationships and experimental records returned by the three searches. The answer model synthesizes these records in a single response, preserves scientific name markers and lists references in order of citation. The system logs the modules queried and the graph nodes matched for each question.

### 2.3. Evaluation and statistical analysis

#### 2.3.1. Questions, scoring and system configurations

We used 50 development questions to evaluate literature retrieval and 246 test questions to evaluate end-to-end performance. We grouped the test questions by their primary intent.

**Q1**. Species taxonomy and morphology (55 questions).

**Q2**. Host plants of pests and feeding relationships of natural enemies (66 questions).

**Q3**. Species distributions and selection of natural enemies for a given location (30 questions).

**Q4**. Results or conditions of specific experiments (77 questions).

**Q5**. Omics data (18 questions).

For the primary analysis, one human evaluator scored the available answers on a four-point scale based on factual accuracy and coverage of key information. Style, tone and fluency did not affect the score.

**3 points**. All relevant statements were correct, and the answer included all key information.

**2 points**. The answer was factually correct but omitted some key details.

**1 point**. The answer was factually correct but omitted so much information that it failed to address the question adequately.

**0 points**. The answer contained a material factual error or no relevant factual information.

We compared four configurations of BiocontrolRAG that differed in the databases available to the system.

**Full**. BiocontrolRAG searched LiteratureDB, BiocontrolDB and ExperienceDB.

**M2**. Only BiocontrolDB was available.

**M3**. Only LiteratureDB was available.

**M4**. BiocontrolDB and ExperienceDB were available.

We also tested eight public model configurations. For each model, we tested all four combinations of web search and reasoning enabled or disabled. We called DeepSeek V4 Pro through the Responses API, with reasoning effort set to none or high and an output limit of 16,384 tokens. For Qwen3.7-Plus, we used the DashScope-compatible chat endpoint, varied enable_search and enable_thinking and limited output to 2,048 tokens.

We set the temperature to 0.1 and the request timeout to 180 s. Other sampling and web search parameters retained their endpoint defaults. If a call failed to return a usable answer, we retried it once with the same settings. We recorded a second failure as a final failure (Table 1).

**Table 1.** API outcomes for 246 questions per configuration. Each cell gives the number of initial failures, successful retries and final failures, in that order.

| **Model and reasoning setting** | **No web access** | **Web access** |
|---|---|---|
| DeepSeek, reasoning off | 1/1/0 | 8/5/3 |
| DeepSeek, reasoning on | 14/14/0 | 158/106/52 |
| Qwen, reasoning off | 0/0/0 | 0/0/0 |
| Qwen, reasoning on | 5/5/0 | 12/10/2 |

#### 2.3.2. Paired comparisons

Within each category, we paired each comparator with the full system by question identifier. We retained pairs with both values available for each metric and did not impute missing values. For answer scores, we counted wins (*W*), ties (*T*) and losses (*L*) from the perspective of the full system. The paired sample size was *n* = *W* + *T* + *L*.

We excluded ties from both the sign effect 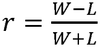 and the two-sided exact sign test. The effect ranges from −1 to +1. Positive values favor the full system and negative values favor the comparator. Each non-tied pair carries equal weight regardless of the size of the score difference. Under the null hypothesis, each system has a 0.5 probability of winning a non-tied pair.

We compared end-to-end latency and logged total token counts using two-sided paired Wilcoxon signed-rank tests with continuity correction. We excluded zero differences. For each combination of category and metric, we applied Holm’s procedure to the 11 comparisons with the full system (Holm, 1979). We considered adjusted *P* values below 0.05 statistically significant.

#### 2.3.3. Exploratory AI assessment

We used ChatGPT 6.3 Astra to reassess all 246 questions across 12 configurations. Model checked core claims against LadybirdBase records, bibliographic records, selected publications and results from Neo4j. We reran 567 distinct system-generated Cypher queries and used 22 additional queries to check specific claims. We applied two additional rules to the 0–3 scale. Lists could receive full credit for correct examples within the requested scope.

We left blank entries unscored and assessed partial answers on the facts provided. We scored fragments without a factual answer as zero and repeated the analysis after excluding them. We ran exact sign tests within each category and separately across all available question pairs, applying Holm’s procedure to each set of 11 tests.

## 3. Results

### 3.1. Overview of BiocontrolBase

At evaluation, LiteratureDB contained 46,130 publications. BiocontrolDB covered 13,819 natural enemy species, 2,809 pest species and 8,492 host plant species. It recorded 52,258 pest–host associations and 16,000 feeding relationships between natural enemies and pests. ExperienceDB contained 5,936 experimental records, 20 genome records, 782 transcriptome records and 1,045 microbiome records, all for ladybird beetles.

BiocontrolRAG answers link to two types of records in DigiBioMuseum+ (Fig. 2A). A species name opens a profile with taxonomic, distribution and interaction records (Fig. 2B). A reference identifier links to publication details and any records extracted from the paper (Fig. 2C).

**Fig. 2.**
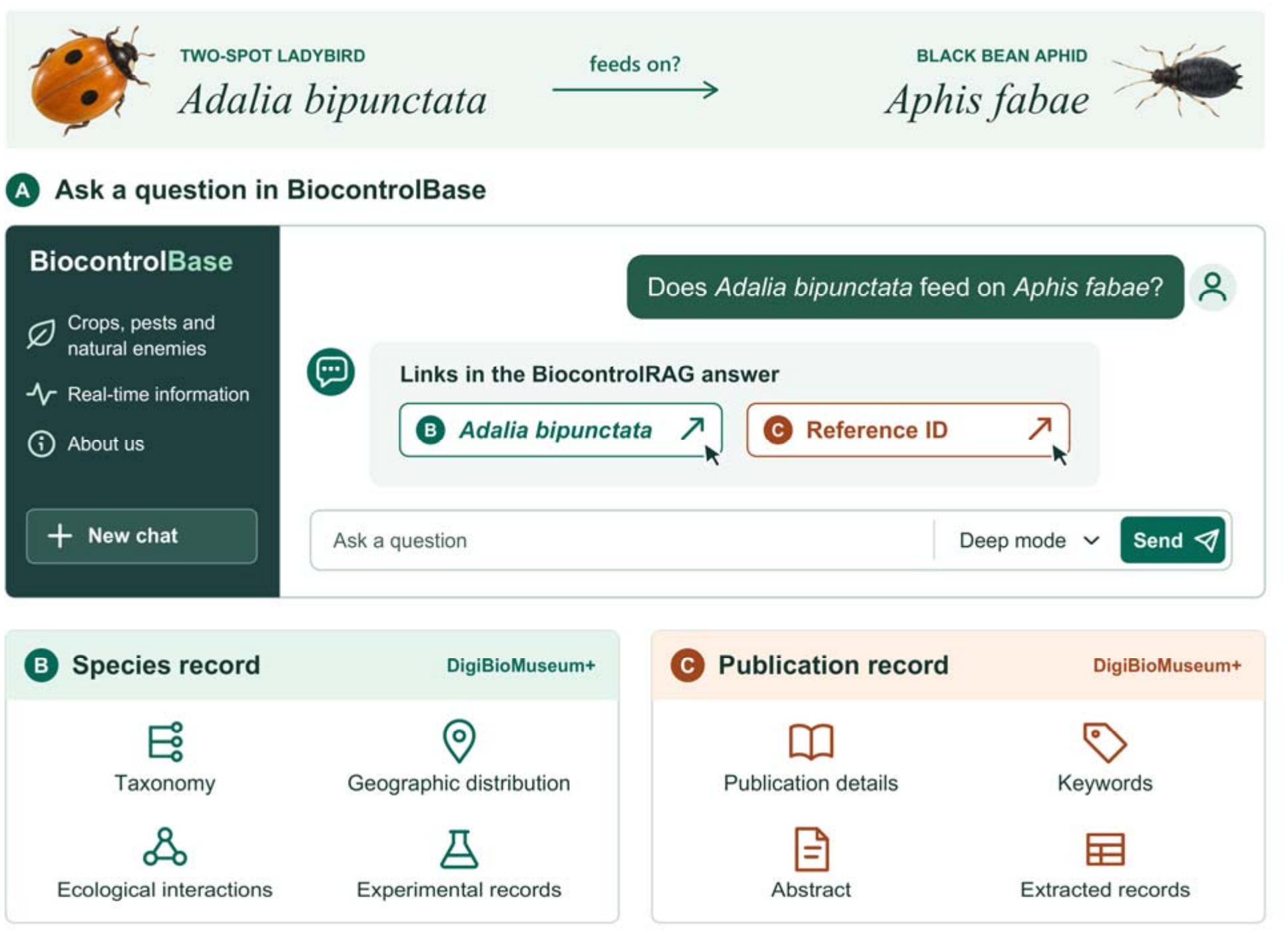
Navigating from a BiocontrolBase answer to species and publication records. (A) A user asks whether the two-spot ladybird (*Adalia bipunctata*) feeds on the black bean aphid (*Aphis fabae*). (B) The species link opens the ladybird’s profile. (C) The reference link opens a publication record. The interface is schematic.

### 3.2. Retrieval and end-to-end evaluation

#### 3.2.1. Scientific name normalization

Exact-match accuracy ranged from 37.04% to 98.94% across the seven methods. Dictionary lookup followed by DeepSeek (method 7) correctly normalized 374 of 378 terms (98.94%). DeepSeek alone (method 6) resolved 360 terms (95.24%), and dictionary lookup followed by hybrid search (method 5) resolved 337 (89.15%).

Method 7 correctly mapped all 167 common names and all 100 abbreviated binomials. It also resolved 79 of 80 misspelled names and 28 of 31 potentially ambiguous names. We therefore used method 7 in BiocontrolRAG.

#### 3.2.2. Literature retrieval

Hybrid retrieval recovered more confirmed question–document pairs than vector search at all six combinations of search and reranking depth (Fig. 3). When both depths were 50, hybrid retrieval recovered 253 pairs, compared with 22 for vector search. Precision at rank 50 was 0.1012 for hybrid retrieval and 0.0088 for vector search. The corresponding mean recall values were 0.3508 and 0.0091, and mean nDCG values were 0.4069 and 0.0203.

**Fig. 3.**
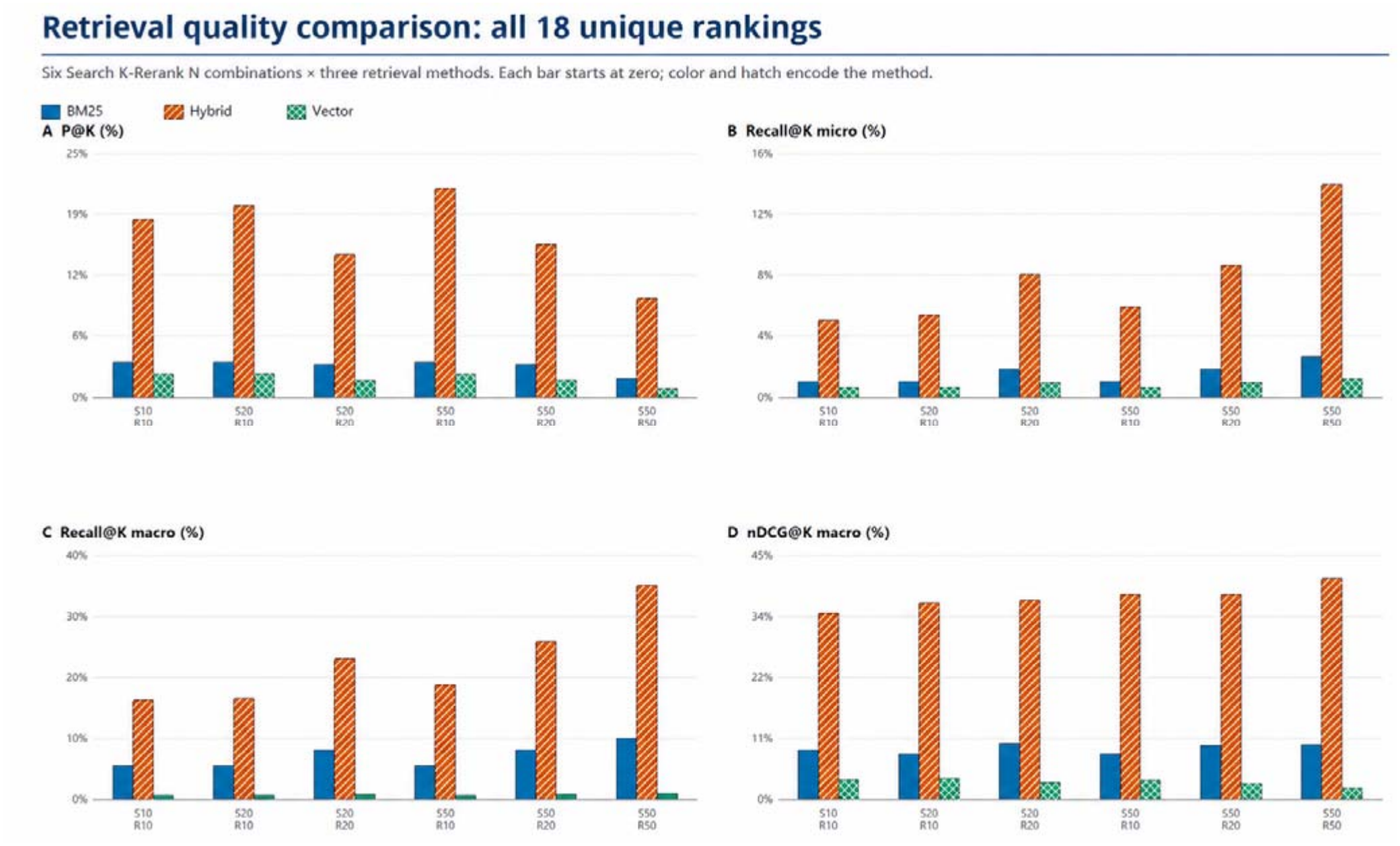
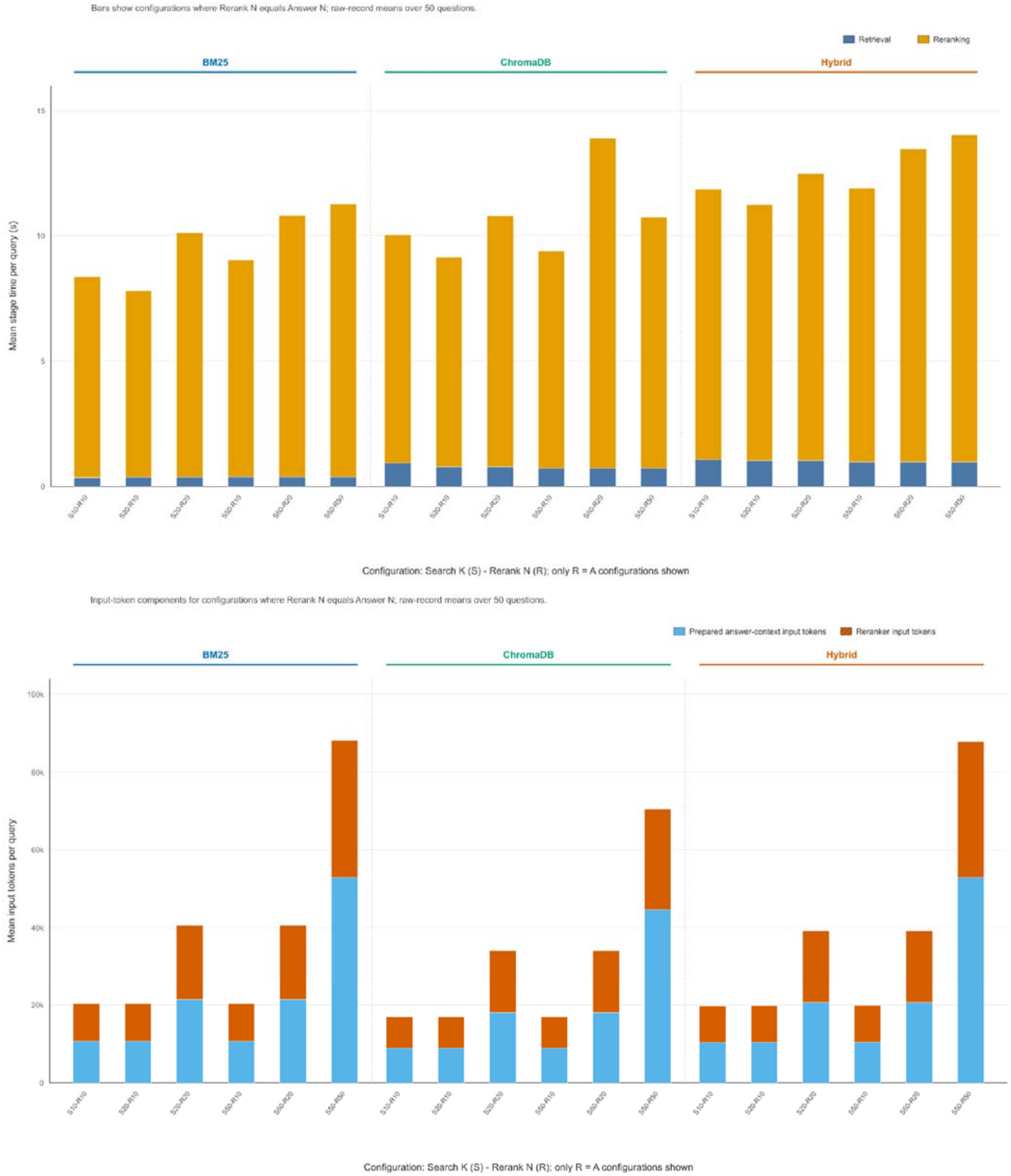
Literature retrieval on 50 development questions. Panels A–D show precision, microaveraged recall, mean recall per question and mean nDCG, respectively. The last two measures use the 36 questions with confirmed relevant documents. S denotes search depth and R the number of documents reranked. BM25 values are provisional because some question identifiers refer to different questions in the relevance judgments. Mean latency for retrieval and reranking (upper chart) and mean input token counts for reranking and the prepared answer context (lower chart). Each bar represents 50 questions with the number of documents in the answer context equal to the reranking depth. These measurements exclude final answer generation.

Matching the BM25 results by question number yielded 48 pairs at the same depth (precision 0.0192, mean recall 0.0997 and mean nDCG 0.1013). However, some question numbers referred to different topics in the BM25 run and the relevance judgments. These provisional values do not support a direct comparison with the other methods.

With the hybrid search depth fixed at 50, precision was highest when we reranked 10 documents (0.2140). Increasing the reranking depth from 10 to 20 raised mean recall from 0.1881 to 0.2586 and reduced precision to 0.1560. We selected a search depth of 50 and a reranking depth of 20 as a compromise between precision and recall in the development set.

For the hybrid search at depth 50, we also compared configurations that passed all reranked documents to the answer context. Increasing the reranking depth from 20 to 50 raised mean retrieval and reranking time from 13.47 to 14.03 s. Mean input token counts for reranking and the prepared context combined rose from 39,261 to 87,837.

#### 3.2.3. Graph query generation

Of the 208 questions requiring a graph query, 204 (98.08%) yielded a query that executed successfully. Five of these queries omitted a required constraint, leaving 199 fully compliant queries (95.67% of 208). Four queries contained syntax errors (Table 2).

**Table 2.** Outcomes for the 208 questions requiring a Cypher query. Percentages may not sum to 100% because of rounding.

| **Outcome** | **Queries** | **Percentage** |
|---|---|---|
| Fully compliant | 199 | 95.67% |
| Executed but omitted a required constraint | 5 | 2.40% |
| Invalid syntax | 4 | 1.92% |

#### 3.2.4. End-to-end performance by question category

The end-to-end evaluation comprised 246 questions across five categories. The full system achieved mean human scores of 2.98 for species identification and morphology (Q1), 2.92 for feeding relationships (Q2), 2.97 for geographic distributions (Q3), 2.66 for experiments (Q4) and 2.72 for omics (Q5) (Fig. 4A). Depending on the availability of scored responses, paired sample sizes ranged from 54 to 55 in Q1, 61 to 66 in Q2, 27 to 30 in Q3, 35 to 77 in Q4 and 17 to 18 in Q5. After Holm correction, the full system scored significantly higher in 38 of 55 category-specific comparisons, outperforming 6, 6, 8, 10 and 8 of the 11 comparators in Q1–Q5, respectively (Fig. 4B and Table S1). No comparator scored significantly higher than the full system in any category.

**Fig. 4.**
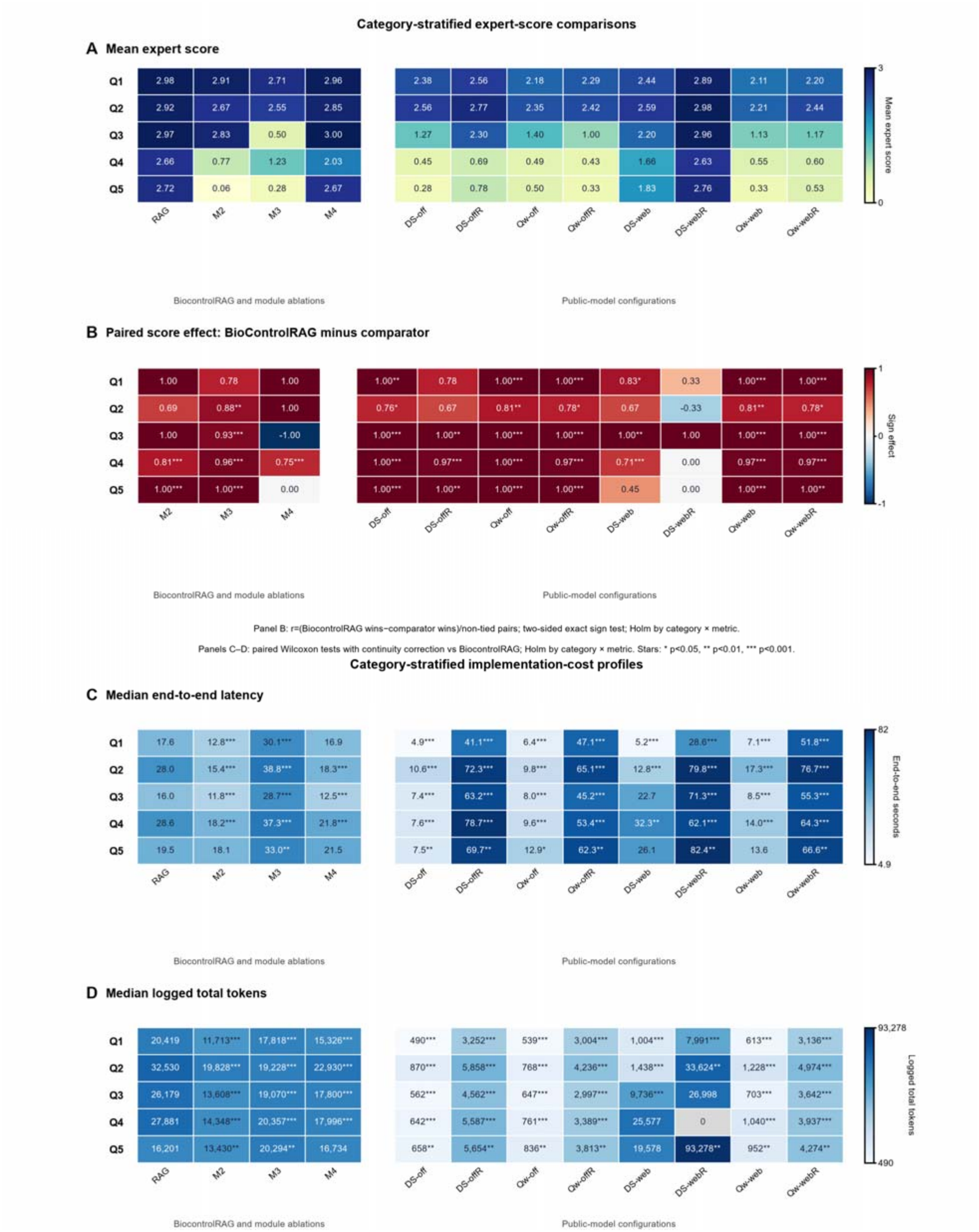
Performance by question category. (A) Mean human scores (0–3). (B) Sign effects among non-tied pairs. Red indicates more wins for the full system, blue more wins for the comparator and white equal wins (Table S1). (C) Median latency (s). (D) Median logged token counts. C and D use logarithmic color scales. Gray marks a recorded zero. Stars mark significance after Holm correction within each category and metric for exact sign tests (B) and Wilcoxon signed-rank tests (C, D) (\**P* < 0.05, \*\**P* < 0.01, \*\*\**P* < 0.001). RAG denotes the full system. M2 uses BiocontrolDB, M3 uses LiteratureDB and M4 uses BiocontrolDB and ExperienceDB. DS and Qw denote DeepSeek and Qwen. The labels off and web indicate disabled and enabled web search, respectively. The suffix R indicates that reasoning was enabled.

Performance differences among the database configurations were relatively small in Q1 and Q2. The full system tied with M2 on 52 of 55 species questions and scored higher on the remaining three. Although the sign effect reached its maximum (r = 1.00), only three non-tied pairs contributed to the test (adjusted P = 0.750). None of the reduced configurations differed significantly from the full system in Q1, and only M3 scored significantly lower in Q2. All median paired differences in these two categories were zero. For distribution questions (Q3), the full system recorded 27 wins, two ties and one loss against M3 (r = 0.93, adjusted P = 2.38 × 10□□) and significantly outperformed seven public model configurations.

The largest number of significant differences occurred in Q4, where the full system outperformed all three reduced configurations (all adjusted P < 0.001) and seven of the eight public model configurations. It recorded 67 wins, three ties and seven losses against M2 and 50 wins, 26 ties and one loss against M3. Against M4, the full system won 28 of the 32 non-tied comparisons (87.5%), with the remaining 45 questions receiving identical scores (r = 0.75). In Q5, the full system scored significantly higher than M2, M3 and six public model configurations, with a median advantage of three points over both M2 and M3. Its scores did not differ significantly from those of M4.

An exploratory assessment using ChatGPT 6.3 Astra yielded numerical scores for 2,896 of the 2,952 question–configuration combinations, with 56 entries remaining blank. Under this assessment, the full system scored significantly higher in 26 of 55 category-specific comparisons, including 4, 1, 7, 6 and 8 comparisons in Q1–Q5, respectively (Table S1). Consistent with the human assessment, AI scores favoured the full system over all three reduced configurations in Q4. When questions were pooled across categories, the full system significantly outperformed 10 of the 11 comparators (Table S2). Excluding 25 incomplete response fragments did not alter the significance of any of the 66 category-specific and pooled comparisons.

DeepSeek with web search and reasoning enabled (DS-webR) was the only public model configuration that showed no significant difference from the full system across all five categories under human assessment. It returned 194 usable responses after retries (Table 1). In Q4, only 35 of 77 questions had paired scores, with five wins for each system and 25 ties (r = 0.00). Similarly, the pooled AI assessment showed no significant difference between the two systems, with 15 wins, 160 ties and 19 losses for the full system (r = −0.12, adjusted P = 0.608).

Median end-to-end latency for the full system was 17.6, 28.0, 16.0, 28.6 and 19.5 s in Q1–Q5, respectively (Fig. 4C). The corresponding median logged token counts were 20,419, 32,530, 26,179, 27,881 and 16,201 (Fig. 4D). Resource logs and scored responses differed in completeness for some configurations. In Q4, for example, DS-webR had 77 token records but only 35 scored responses. Its recorded median of zero therefore cannot be interpreted as actual token consumption.

## 4. Discussion

The value of searching all three databases depended on the question. For taxonomy and morphology, the full system averaged 2.98 out of 3 and showed no significant advantage over any reduced configuration. With scores so close to the upper limit, the scale left little room to distinguish the systems. For experimental questions, by contrast, the full system scored significantly higher than all three reduced configurations. Even against M4, which already included the experimental records, the full system gained points on 28 questions and lost points on four.

These differences matter because evidence of a feeding relationship, a geographic record and a measured control effect answer different questions. A record of predation identifies a potential interaction. A distribution record can establish that the species has been reported in a region. Assessing efficacy also requires evidence about the conditions and outcomes of an experiment. The comparison with M4 suggests that publications can complement structured experimental records. The comparison with M2 is harder to interpret because it removes two sources at once. Isolating the contribution of ExperienceDB would require a configuration that combines LiteratureDB and BiocontrolDB without ExperienceDB.

The component tests identified two ways a search can fail even when it returns a result. Three of the four normalization errors involved potentially ambiguous names. An incorrect match at this step can redirect a search to the wrong species. Similarly, five graph queries executed successfully but omitted a required constraint. For example, a query that omitted a geographic restriction could return a valid species record from outside the requested region. Checking whether a query runs would miss this type of error.

The literature evaluation also illustrates how the reference set affects interpretation. Hybrid retrieval recovered more confirmed pairs than vector search, but 14 of the 50 questions had no confirmed relevant document. Screening may have missed relevant papers, so a missing judgment cannot establish that the literature contains no evidence. The mismatch between some BM25 queries and their relevance judgments also prevents us from estimating the gain over lexical search alone.

Agricultural assistants increasingly combine several sources of evidence (Han et al., 2026; Yang et al., 2025). In BiocontrolBase, a species name links to taxonomic, distribution and feeding records (Fig. 2B). Citations link to publication details and, when available, keywords and abstracts (Fig. 2C). A user can thus check whether a cited paper concerns the requested species and experimental conditions. The presence of a link alone does not establish that the source supports every claim. The web interface is available at http://47.119.36.150:8006/index.html.

One human evaluator scored the answers. The AI assessment also favored the full system over all three reduced configurations in Q4. Using some of the same databases for retrieval and verification may have favored systems with access to those records. The two assessments differed in answer sets and scoring rules, so they cannot establish inter-rater agreement. The AI assessment focused on core claims and did not verify every citation. Missing answers further limit interpretation. For DS-webR, fewer than half of the experimental questions had paired scores. A non-significant result on this subset cannot establish equivalence. Differences in output limits, evaluation runs and token logging also limit cost comparisons.

The experimental and omics records currently cover only ladybird beetles. Future evaluations should include other natural enemy groups and independent specialists scoring previously unseen questions. Database snapshots and documented decisions on conflicting names and associations would make each evaluation reproducible.

## 5. Conclusions

BiocontrolBase brings publications, ecological relationships and experimental records into a single searchable resource. The clearest benefit of combining these sources emerged for experimental questions. For taxonomy and morphology, we detected no such advantage. The platform lets researchers trace an answer back to its sources and assess whether the evidence applies to their particular species, location and experimental conditions.

## Acknowledgment

This work was supported by the Shenzhen Science and Technology Program (Grant No. JCYJ20250604175510013), National Key R&D Program of China (Grant No. 2023YFD1400600), Comprehensive Scientific Investigation of Biodiversity in Nanling National Park (Grant No. 2025267), and National Natural Science Foundation of China (Grant No. 32330064).

## Supplementary tables

**Table S1.** Paired comparisons of the full system with each alternative configuration. Q1 covers taxonomy and morphology, Q2 feeding relationships and Q3 geographic distributions and local selection of natural enemies. Paired comparisons for experimental questions (Q4) and omics questions (Q5).

| **Comparison** |  | **Human evaluation (Fig. 4B)** |  |  |  | **Exploratory AI assessment** |  |  |  |
| **Group** | **Comparator** | ***n*** | ***W* / *T* / *L*** | ***r*** | **Adjusted *P*** | ***n*** | ***W* / *T* / *L*** | ***r*** | **Adjusted *P*** |
|---|---|---|---|---|---|---|---|---|---|
| **Q1** | M2 | 55 | 3 / 52 / 0 | 1.00 | 0.750 | 55 | 1 / 53 / 1 | 0.00 | 1.000 |
|  | M3 | 55 | 8 / 46 / 1 | 0.78 | 0.195 | 55 | 6 / 49 / 0 | 1.00 | 0.156 |
|  | M4 | 55 | 1 / 54 / 0 | 1.00 | 1.000 | 55 | 0 / 54 / 1 | −1.00 | 1.000 |
|  | DS-off | 55 | 13 / 42 / 0 | 1.00 | 0.002 | 55 | 9 / 45 / 1 | 0.80 | 0.129 |
|  | DS-offR | 55 | 8 / 46 / 1 | 0.78 | 0.195 | 55 | 10 / 44 / 1 | 0.82 | 0.082 |
|  | Qw-off | 55 | 16 / 39 / 0 | 1.00 | <0.001 | 55 | 13 / 42 / 0 | 1.00 | 0.002 |
|  | Qw-offR | 55 | 14 / 41 / 0 | 1.00 | <0.001 | 55 | 15 / 40 / 0 | 1.00 | <0.001 |
|  | DS-web | 55 | 11 / 43 / 1 | 0.83 | 0.038 | 55 | 8 / 46 / 1 | 0.78 | 0.156 |
|  | DS-webR | 54 | 2 / 51 / 1 | 0.33 | 1.000 | 54 | 2 / 51 / 1 | 0.33 | 1.000 |
|  | Qw-web | 55 | 16 / 39 / 0 | 1.00 | <0.001 | 55 | 15 / 40 / 0 | 1.00 | <0.001 |
|  | Qw-webR | 55 | 16 / 39 / 0 | 1.00 | <0.001 | 54 | 15 / 39 / 0 | 1.00 | <0.001 |
| **Q2** | M2 | 66 | 11 / 53 / 2 | 0.69 | 0.112 | 66 | 0 / 63 / 3 | −1.00 | 1.000 |
|  | M3 | 66 | 16 / 49 / 1 | 0.88 | 0.002 | 66 | 9 / 54 / 3 | 0.50 | 1.000 |
|  | M4 | 66 | 3 / 63 / 0 | 1.00 | 0.500 | 66 | 1 / 63 / 2 | −0.33 | 1.000 |
|  | DS-off | 66 | 15 / 49 / 2 | 0.76 | 0.014 | 66 | 11 / 50 / 5 | 0.38 | 1.000 |
|  | DS-offR | 66 | 10 / 54 / 2 | 0.67 | 0.154 | 66 | 10 / 51 / 5 | 0.33 | 1.000 |
|  | Qw-off | 66 | 19 / 45 / 2 | 0.81 | 0.002 | 66 | 17 / 44 / 5 | 0.55 | 0.169 |
|  | Qw-offR | 66 | 16 / 48 / 2 | 0.78 | 0.010 | 66 | 14 / 47 / 5 | 0.47 | 0.509 |
|  | DS-web | 66 | 10 / 54 / 2 | 0.67 | 0.154 | 66 | 11 / 50 / 5 | 0.38 | 1.000 |
|  | DS-webR | 61 | 1 / 58 / 2 | −0.33 | 1.000 | 61 | 4 / 53 / 4 | 0.00 | 1.000 |
|  | Qw-web | 66 | 19 / 45 / 2 | 0.81 | 0.002 | 66 | 19 / 43 / 4 | 0.65 | 0.029 |
|  | Qw-webR | 66 | 16 / 48 / 2 | 0.78 | 0.010 | 65 | 17 / 43 / 5 | 0.55 | 0.169 |
| **Q3** | M2 | 30 | 3 / 27 / 0 | 1.00 | 0.750 | 30 | 2 / 27 / 1 | 0.33 | 1.000 |
|  | M3 | 30 | 27 / 2 / 1 | 0.93 | <0.001 | 30 | 23 / 7 / 0 | 1.00 | <0.001 |
|  | M4 | 30 | 0 / 29 / 1 | −1.00 | 1.000 | 30 | 1 / 28 / 1 | 0.00 | 1.000 |
|  | DS-off | 30 | 21 / 9 / 0 | 1.00 | <0.001 | 30 | 19 / 11 / 0 | 1.00 | <0.001 |
|  | DS-offR | 30 | 11 / 19 / 0 | 1.00 | 0.004 | 30 | 15 / 15 / 0 | 1.00 | <0.001 |
|  | Qw-off | 30 | 17 / 13 / 0 | 1.00 | <0.001 | 30 | 20 / 10 / 0 | 1.00 | <0.001 |
|  | Qw-offR | 30 | 21 / 9 / 0 | 1.00 | <0.001 | 29 | 22 / 7 / 0 | 1.00 | <0.001 |
|  | DS-web | 30 | 12 / 18 / 0 | 1.00 | 0.002 | 30 | 7 / 22 / 1 | 0.75 | 0.281 |
|  | DS-webR | 27 | 1 / 26 / 0 | 1.00 | 1.000 | 27 | 4 / 23 / 0 | 1.00 | 0.375 |
|  | Qw-web | 30 | 20 / 10 / 0 | 1.00 | <0.001 | 30 | 21 / 9 / 0 | 1.00 | <0.001 |
|  | Qw-webR | 29 | 20 / 9 / 0 | 1.00 | <0.001 | 30 | 23 / 7 / 0 | 1.00 | <0.001 |
| **Q4** | M2 | 77 | 67 / 3 / 7 | 0.81 | <0.001 | 77 | 50 / 24 / 3 | 0.89 | <0.001 |
|  | M3 | 77 | 50 / 26 / 1 | 0.96 | <0.001 | 77 | 34 / 37 / 6 | 0.70 | <0.001 |
|  | M4 | 77 | 28 / 45 / 4 | 0.75 | <0.001 | 77 | 14 / 61 / 2 | 0.75 | 0.025 |
|  | DS-off | 77 | 69 / 8 / 0 | 1.00 | <0.001 | 77 | 28 / 30 / 19 | 0.19 | 0.486 |
|  | DS-offR | 77 | 61 / 15 / 1 | 0.97 | <0.001 | 77 | 27 / 34 / 16 | 0.26 | 0.474 |
|  | Qw-off | 76 | 65 / 11 / 0 | 1.00 | <0.001 | 77 | 34 / 33 / 10 | 0.55 | 0.003 |
|  | Qw-offR | 77 | 65 / 11 / 1 | 0.97 | <0.001 | 77 | 44 / 20 / 13 | 0.54 | <0.001 |
|  | DS-web | 74 | 36 / 32 / 6 | 0.71 | <0.001 | 77 | 24 / 36 / 17 | 0.17 | 0.486 |
|  | DS-webR | 35 | 5 / 25 / 5 | 0.00 | 1.000 | 35 | 4 / 20 / 11 | −0.47 | 0.474 |
|  | Qw-web | 77 | 65 / 11 / 1 | 0.97 | <0.001 | 77 | 32 / 31 / 14 | 0.39 | 0.057 |
|  | Qw-webR | 77 | 66 / 10 / 1 | 0.97 | <0.001 | 76 | 44 / 21 / 11 | 0.60 | <0.001 |
| **Q5** | M2 | 18 | 17 / 1 / 0 | 1.00 | <0.001 | 18 | 15 / 3 / 0 | 1.00 | <0.001 |
|  | M3 | 18 | 16 / 2 / 0 | 1.00 | <0.001 | 18 | 14 / 4 / 0 | 1.00 | 0.001 |
|  | M4 | 18 | 1 / 16 / 1 | 0.00 | 1.000 | 18 | 8 / 8 / 2 | 0.60 | 0.328 |
|  | DS-off | 18 | 16 / 2 / 0 | 1.00 | <0.001 | 18 | 11 / 6 / 1 | 0.83 | 0.025 |
|  | DS-offR | 18 | 13 / 5 / 0 | 1.00 | 0.001 | 18 | 13 / 4 / 1 | 0.86 | 0.013 |
|  | Qw-off | 18 | 14 / 4 / 0 | 1.00 | <0.001 | 18 | 11 / 7 / 0 | 1.00 | 0.008 |
|  | Qw-offR | 18 | 15 / 3 / 0 | 1.00 | <0.001 | 18 | 13 / 4 / 1 | 0.86 | 0.013 |
|  | DS-web | 18 | 8 / 7 / 3 | 0.45 | 0.680 | 18 | 4 / 10 / 4 | 0.00 | 1.000 |
|  | DS-webR | 17 | 2 / 13 / 2 | 0.00 | 1.000 | 17 | 1 / 13 / 3 | −0.50 | 1.000 |
|  | Qw-web | 18 | 15 / 3 / 0 | 1.00 | <0.001 | 18 | 12 / 6 / 0 | 1.00 | 0.004 |
|  | Qw-webR | 17 | 13 / 4 / 0 | 1.00 | 0.001 | 18 | 13 / 4 / 1 | 0.86 | 0.013 |

Counts give wins (*W*), ties (*T*) and losses (*L*) for the full system among *n* pairs. Only non-ties contribute to *r*. Holm correction applies to the 11 exact sign tests per category and assessment. Codes follow Fig. 4.
In Q3, the AI assessment gave the full system four wins and 23 ties against DS-webR. All four non-tied pairs favored the full system (*r* = 1.00), but the two-sided test gave *P* = 0.125 before correction and *P* = 0.375 after correction.
Paired counts reflect score availability, which can differ from API success (Table 1). For Qw-off on question 211, the API returned an answer, but the export contained only “2” in the answer field and text in the score field. The human analysis omitted this pair. The AI assessment treated the exported entry as a fragment.

**Table S2.** Exploratory AI assessment across all 246 questions. We pooled paired scores by question and applied Holm’s procedure to the 11 two-sided exact sign tests.

| **Comparator** | ***n*** | **Wins** | **Ties** | **Losses** | **Non-ties** | ***r*** | **Adjusted *P*** |
|---|---|---|---|---|---|---|---|
| M2 | 246 | 68 | 170 | 8 | 76 | 0.79 | <0.001 |
| M3 | 246 | 86 | 151 | 9 | 95 | 0.81 | <0.001 |
| M4 | 246 | 24 | 214 | 8 | 32 | 0.50 | 0.016 |
| DS-off | 246 | 78 | 142 | 26 | 104 | 0.50 | <0.001 |
| DS-offR | 246 | 75 | 148 | 23 | 98 | 0.53 | <0.001 |
| Qw-off | 246 | 95 | 136 | 15 | 110 | 0.73 | <0.001 |
| Qw-offR | 245 | 108 | 118 | 19 | 127 | 0.70 | <0.001 |
| DS-web | 246 | 54 | 164 | 28 | 82 | 0.32 | 0.016 |
| DS-webR | 194 | 15 | 160 | 19 | 34 | −0.12 | 0.608 |
| Qw-web | 246 | 99 | 129 | 18 | 117 | 0.69 | <0.001 |
| Qw-webR | 243 | 112 | 114 | 17 | 129 | 0.74 | <0.001 |

Against M2, the full system won 68 of the 76 non-tied pairs (89.5%), giving *r* = (68 − 8)/(68 + 8) = 0.79. The 170 ties contribute to *n* alone. Each non-tied pair has equal weight in the pooled analysis.

